# White noise intensity and sex interact to shape conditioned freezing and flight in mice

**DOI:** 10.64898/2026.12.15.774290

**Authors:** Yumnah Siddiqui, Jose Antonio Noriega-Prieto, Jonathan P. Fadok

## Abstract

**Introduction:** Animals respond to escalating danger by transitioning from freezing to escape, but the sensory features governing this switch, and whether they act differently in males and females, remain poorly understood.

**Methods:** We used a five-day flight-conditioning paradigm in male and female C57BL/6J mice. A serial compound stimulus consisted of a 75 dB, 7.5 kHz tone followed by white noise presented at 40, 75, or 90 dB in independent groups. Freezing, locomotor speed, escape jumps, and a composite flight score were quantified during conditioning and recall in neutral and threat contexts. Following threat-context recall, c-Fos expression was quantified in seven forebrain regions.

**Results:** Tone-evoked freezing and white noise-evoked flight increased across conditioning, but flight varied nonlinearly with intensity and sex. Male flight peaked at 75 dB, with males exceeding females, whereas females exceeded males at 90 dB. Training intensity also increased subsequent tone-evoked freezing during recall, with the pattern of responding shaped by sex. In contrast, flight scores returned to near-baseline levels during unreinforced recall, revealing a dissociation between the acquisition and later expression of flight. Exploratory c-Fos mapping suggested distinct patterns of regional recruitment across sex and intensity, with stronger basal forebrain, amygdala, and hippocampal recruitment in males after recall in the 75 dB group, and stronger prefrontal recruitment in females after recall in the 90 dB group.

**Conclusion:** White noise intensity does not produce a monotonic escalation of defensive behavior. Instead, intensity and sex interact to shape the transition between freezing and flight, while the dissociation between conditioning and recall indicates that conditioned freezing and flight differ in the conditions required for their expression. These findings identify candidate regional substrates for sex-dependent defensive state selection.

## Introduction

Survival depends on the ability to detect threats and select defensive responses that are appropriately coordinated to the nature and proximity of danger. Across species, animals express a repertoire of defensive behaviors that shift according to threat imminence, escalating from risk assessment, through freezing, to vigorous escape (Blanchard and Blanchard, 1969; Bolles, 1970; Fanselow and Lester, 1988). The predatory imminence framework formalizes this organization, postulating that as the perceived distance to a threat decreases, defensive behavior transitions from pre- and post-encounter modes, typically expressed as freezing, to circa-strike modes, expressed as explosive flight (Perusini and Fanselow, 2015; Fanselow et al., 2019). Understanding how the nervous system selects between these defensive modes is of considerable clinical relevance, as the dysregulation of defensive responses is a core feature of post-traumatic stress disorder (PTSD), panic disorder, and other anxiety-related conditions (McTeague and Lang, 2012; Kozlowska et al., 2015; Tovote et al., 2015).

Classical Pavlovian fear conditioning has been an indispensable tool for dissecting the neural basis of fear learning, yet most studies quantify conditioned fear only through freezing behavior (Gruene et al., 2015; Bouton et al., 2021). While freezing is a robust and readily measured readout, an exclusive focus on it masks the dynamic, multidimensional structure of the defensive repertoire and the mechanisms governing transitions between defensive states. To address this limitation, the serial compound stimulus (SCS) paradigm was developed to reliably produce both freezing and flight within individual conditioning trials (Fadok et al., 2017). In this paradigm, a conditioned stimulus consisting of a pure tone followed by white noise (WN) is paired with an aversive footshock; after conditioning, the tone component evokes freezing whereas the WN component drives a switch to high-intensity flight, including escape jumping. This transition from freezing to flight has been replicated across laboratories in both mice and rats (Dong et al., 2019; Hersman et al., 2020; Totty et al., 2021), and has provided a powerful behavioral platform for identifying the central amygdala microcircuits and top-down cortical pathways that mediate between freezing and flight (Fadok et al., 2017; Borkar et al., 2024).

Despite these insights, how specific acoustic properties of white noise trigger the transition from freezing to flight remains a central, unresolved question. One influential view holds that the switch reflects learned temporal proximity to the footshock, such that the WN, being closer in time to the unconditioned stimulus, signals greater threat imminence (Dong et al., 2019). An alternative view emphasizes the intrinsic sensory properties of the WN itself. Hersman and colleagues reported that audio frequency content and sound pressure level, rather than temporal relationship to the footshock, are the key determinants of SCS-evoked defensive behavior, and that WN elicits stronger physiological and behavioral responses than pure tones even prior to conditioning (Hersman et al., 2020). Consistent with a role for stimulus intensity, additional work has shown that louder auditory cues evoke more flight than quieter ones, and that highly salient stimuli can drive escape responses with minimal conditioning (Furuyama et al., 2023). More recently, dissection of the associative and non-associative contributions to the SCS ethogram has indicated that, while stimulus salience and shock-induced sensitization promote some defensive responsiveness, the associative pairing of the WN with threat is required for robust, high-intensity flight (Le et al., 2024). Together, these studies suggest that the magnitude and strategy of defensive behavior are mutually shaped by the physical salience of the threat-predictive cue and its learned association with danger, yet WN intensity has not been varied parametrically across fully conditioned cohorts of both sexes, nor related to patterns of brain activation.

A further consideration is biological sex, which has historically been underrepresented in fear conditioning research despite increasing evidence for sex differences in defensive behavior. In the SCS paradigm, female mice display greater freezing than males under certain conditions, including elevated freezing to WN (Borkar et al., 2020), whereas in other conditioning models responses such as darting are more prevalent in female rats (Gruene et al., 2015). Because the balance between defensive modes may be differentially shaped by sex, characterizing how males and females respond across a range of threat intensities is essential for a more complete description of defensive strategy selection.

Here, we systematically modified the intensity of the WN component of the SCS (40, 75, or 90 dB) while holding the pure tone component identical across all groups to investigate the contribution of threat-cue intensity to the selection of defensive behavior. Using a five-day paradigm of habituation, conditioning, and recall in both neutral and threat contexts in male and female C57BL/6J mice, we quantified freezing along with flight (a composite flight score, together with its speed and escape jump components) to determine how WN intensity shapes defensive behavior. To assess whether high-intensity threat cues potentially promote generalization, a novel tone probe was delivered at the end of recall in the threat context. Finally, we mapped c-Fos expression following threat-context recall across seven forebrain regions implicated in defensive behavior: the prelimbic (PL), infralimbic (IL), and dorsal peduncular (DP) cortices, the basal forebrain (BF), dorsal hippocampal CA1, and the basolateral (BLA) and central (CeA) amygdala, to ask whether patterns of neuronal recruitment track behavioral organization. We hypothesized that increasing WN intensity would bias the defensive repertoire toward active escape in an intensity-dependent and potentially sex-dependent manner, and that this behavioral escalation would be accompanied by distinct patterns of forebrain neuronal activation. By modulating threat-cue intensity within an established conditioned-flight framework, this work aims to clarify the stimulus factors that govern emotional state transitions between defensive modes.

## Materials and Methods

### Animal Subjects

Adult male and female C57BL/6J mice (Jackson Laboratory, Bar Harbor, ME, USA), aged 3-6 months at the start of behavioral testing, were used. Mice were housed (2-4 mice per cage) in same-sex groups under a 12 h light/dark cycle, with *ad libitum* access to food and water. All behavioral experiments were conducted during the light phase. Independent mice were randomly assigned to one of three WN-intensity conditions (40, 75, or 90 dB) in balanced experimental batches to ensure that all conditions were represented concurrently, with ages balanced across sex and WN intensity groups. Final behavioral sample sizes were 9, 8, and 9 males and 7, 7, and 7 females at 40, 75, and 90 dB, respectively (total N = 47). A subset of animals from these behavioral groups (4 males and 4 females per WN intensity condition; *N* = 24 total) was randomly selected for c-Fos immunohistochemistry. No animals were excluded from the analysis. Estrous cycle stage was not monitored, because female mice tested without regard to cycle stage are not more variable than males across behavioral endpoints (Prendergast et al., 2014). All procedures were performed in accordance with institutional guidelines and were approved by the Tulane University Institutional Animal Care and Use Committee.

### Apparatus

Behavioral testing was conducted in two distinct contexts that differed in geometry, flooring, and odor. Both contexts were housed inside a sound-attenuating enclosure. The conditioning/threat context (Context A) consisted of a modular fear conditioning chamber (ENV-307W, Med Associates, Inc., Fairfax, VT, USA) with metal grid floor and walls composed of polycarbonate, stainless steel, and polyurethane. This context was used for fear conditioning (F1, F2) and threat-context recall (Rt) and was cleaned with 70% ethanol between animals. The neutral context (Context B) consisted of a transparent acrylic cylinder (30 cm diameter; 30 cm height) with a smooth acrylic floor. This context was used for habituation and for neutral-context recall (Rn) and was cleaned with 1% acetic acid between animals. During conditioning, alternating-current footshocks were delivered through the grid floor using a shock generator (ENV-414S, Med Associates, Inc.). Auditory stimuli were generated with a programmable audio generator (ANL-926, Med Associates, Inc.) and were delivered via an overhead speaker (ENV-224AM, Med Associates, Inc.). Stimulus and footshock delivery were controlled using Med-PC software (Med Associates, Inc.).

### Serial Compound Stimulus (SCS)

The serial compound stimulus (SCS) was presented as previously described (Fadok et al., 2017; Borkar et al., 2020; Borkar and Fadok, 2021). The 20 s SCS consisted of ten 7.5 kHz pure-tone pips (500 ms pips, delivered at 1 Hz for 10 s) followed immediately by ten white-noise (WN) pips (500 ms pips, delivered at 1 Hz for 10 s). Tone intensity was held constant at 75 dB across all experimental groups, whereas WN intensity was set to 40, 75, or 90 dB according to the assigned experimental condition. Before behavioral testing, sound levels were calibrated using a sound level meter (Gain Express, SLM-25) with a measurement range of 30-130 dB and using A-frequency weighting (dBA) and Fast time weighting (125 ms time constant). The environmental noise ranged from 36-38 dB, though peaks of 40 dB were still perceived.

### Behavioral Protocol

The five-day flight-conditioning paradigm consisted of habituation, two conditioning sessions, and recall in the neutral and threat contexts (**Figure 1A-C**). Each session began with a 180 s baseline period, and SCS presentations were separated by pseudorandom interstimulus intervals (ISIs) of 90-100 s on Day 1 (habituation; Habit.), 90-150 s on Days 2 and 3 (conditioning sessions F1 and F2), and 100-110 s on Days 4 and 5 (recall in the neutral and threat contexts). On Day 1 (Habit.), mice were placed in the neutral context (Context B) and received four presentations of the SCS without footshock. On Days 2 and 3 (F1 and F2), mice were placed in the conditioning/threat context (Context A) and received five SCS-footshock pairings. Each SCS was paired with a 1 s, 0.7 mA footshock that occurred immediately after the last WN pip. On Day 4, mice underwent neutral-context recall (Rn) in Context B and received four SCS presentations without footshock. On Day 5, mice underwent threat-context recall (Rt) in Context A and received four SCS presentations without footshock. Following the final SCS presentation on Day 5, mice received one presentation of a novel 3 kHz tone at 75 dB (500 ms pips delivered at 1 Hz for 10 s) 200 s after the final SCS to assess auditory fear generalization. The sequence of ISIs differed across sessions to reduce temporal predictability.

**Figure 1.**
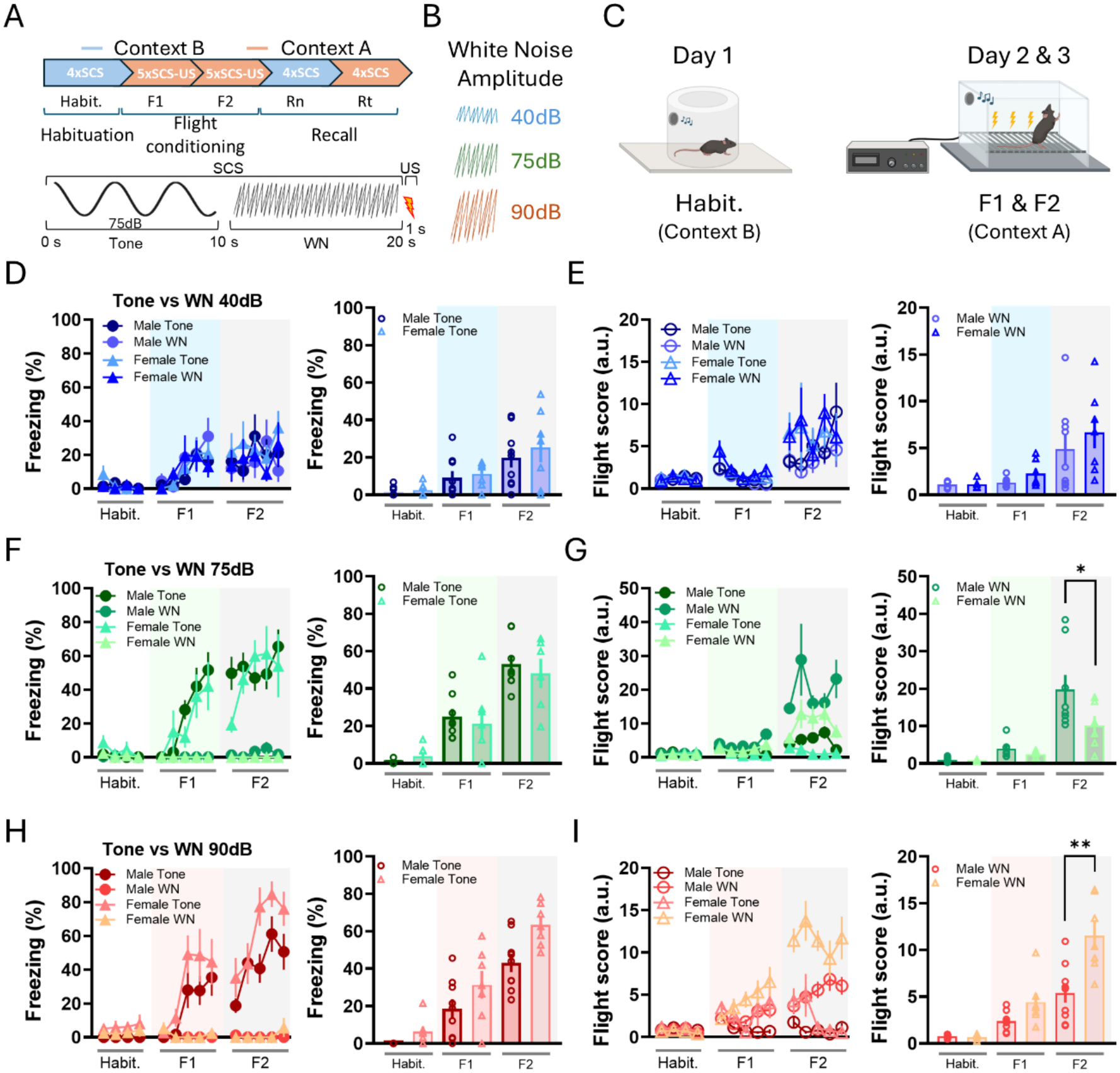
White noise intensity scales conditioned freezing and flight during SCS fear conditioning, with an intensity-dependent sex difference in flight. **(A)** SCS paradigm and five-day protocol. **(B)** WN intensity was increased between independent cohorts. **(C)** Behavioral contexts used for habituation and for conditioning. **(D-I)** Conditioned freezing and flight (D, F, H) *left*, trial by trial time course across Habituation (Habit.), F1 and F2 in males and females for conditioned freezing to the tone and WN at 40, 75 and 90 dB WN respectively across sessions; *Right*, per session freezing means to the tone (male vs female) (E, G, I) *left*, trial by trial time course across Habituation (Habit.), F1 and F2 in males and females for conditioned flight to the tone and WN at 40, 75, and 90 dB respectively across sessions; *Right*, per session flight means to the WN (male vs female) (flight score baseline ≈ 1.0, dotted line). Freezing and flight increased across conditioning at every intensity. Tone-evoked freezing increased across sessions (main effect of session: 40 dB F (1.36, 19.10) = 16.06, p = 0.0003; 75 dB F (1.41, 26.93) = 47.69, p < 0.0001; 90 dB F (1.74, 24.39) = 76.95, p < 0.0001) and its magnitude at the end of conditioning (F2) scaled with intensity (two-way ANOVA on F2 freezing, main effect of intensity F (2, 40) = 17.28, p < 0.0001). Flight to the WN likewise increased across sessions (40 dB F(1.08, 15.13) = 13.63, p = 0.0018; 75 dB F(1.08, 21.09) = 27.21, p < 0.0001; 90 dB F(1.21, 25.57) = 47.21, p < 0.0001) and showed an intensity-dependent sex difference (two-way ANOVA on F2 flight: intensity p = 0.001, intensity × sex interaction p = 0.004, sex p = 0.77): at 75 dB males exceeded females (session × sex p = 0.044; F2 male vs female p = 0.045), whereas at 90 dB females exceeded males (session × sex p = 0.007; F2 male vs female p = 0.006). Freezing acquisition showed no session × sex interaction at any intensity; a 90 dB sex main effect (females > males overall, p = 0.012) is reported in the text. Data are mean ± SEM; n = 9/8/9 males and 7/7/7 females at 40/75/90 dB. *p < 0.05, **p < 0.01, ***p < 0.001.

### Behavioral Recording and Analysis

Behavioral sessions were recorded from above using a Pike camera (Allied Vision, Stadtroda, Germany) at 640×480 pixel resolution, 30 frames per second. TTL pulses marking the onset and offset of the tone, WN, and footshock were recorded using Omniplex software (Plexon, Dallas, Texas, USA), allowing behavioral data to be aligned with stimulus events. Animal position was extracted frame by frame using contour tracking in Cineplex software (version 3.3.0, Plexon). Pixel coordinates were converted to centimeters using spatial calibration derived from the known dimensions of each behavioral context, and locomotor speed was calculated from the animal’s center of gravity.

Freezing was defined as the absence of movement other than respiration for at least 1 s and was quantified as the percentage of each baseline, tone, and WN epoch spent freezing. Automated freezing detection used CinePlex Editor software (Plexon Inc.) applied to frame-to-frame motion vectors (AVI Motion) smoothed with a 0.50-s moving average filter, an empirically calibrated movement threshold established 10 units above the baseline video noise floor, and a 0.20-s gap-merge window, and classifications were reviewed by an observer blinded to experimental condition. Escape jumps were scored manually by a blinded observer and were defined as events in which all four paws left the chamber floor. Flight was quantified using a composite score calculated as (Speed_CS_/Speed_pre-SCS_ + # Jumps). Speed was normalized to a 10 s pre-SCS period for each trial, resulting in a baseline flight score of approximately 1.0. Trial-level values were averaged to obtain session-level flight scores. Speed (cm/s) and escape jumps were also analyzed separately during the tone and WN periods.

### Tissue Processing and Immunohistochemistry

Approximately 90 min after completion of the Day 5 threat-context recall session, including the novel-tone probe, mice were deeply anesthetized with tribromoethanol (Avertin; 250 mg/kg, i.p.) and transcardially perfused with 15-20 mL phosphate-buffered saline (PBS), followed by 20-30 mL 4% paraformaldehyde (PFA) in PBS. Brains were removed and postfixed overnight in 4% PFA at 4 °C. Coronal sections were subsequently collected at a thickness of 50 µm using a vibratome (VT1000S, Leica Biosystems) and stored in 0.02% sodium azide in PBS at 4 °C until immunohistochemical processing.

Free-floating sections were washed in PBS and blocked for 1 h at room temperature in PBS containing 5% normal goat serum and 0.3% Triton X-100. Sections were incubated overnight at 4 °C with guinea pig anti-c-Fos primary antibody (Cedarlane; catalog no. 226 308; RRID: AB_2905595; 1:1,500). Following three 15 min washes in PBS, sections were incubated with goat anti-guinea pig Alexa Fluor 647 secondary antibody (Abcam; catalog no. ab150187; RRID: AB_2827756; 1:500) for 2 h at room temperature. Sections were then washed, mounted on microscope slides, and coverslipped using mounting medium containing DAPI (Vector Laboratories, H-1200-10). Images were acquired using an Olympus FV3000 confocal microscope with a 10x objective (0.40 NA). Sections from the different sex and WN-intensity groups were processed in balanced batches, and identical acquisition settings were used across groups.

### Cell Quantification

c-Fos-positive cells were quantified in the prelimbic cortex (PL), infralimbic cortex (IL), dorsal peduncular cortex (DP), basal forebrain (BF; substantia innominata, horizontal limb of the diagonal band of Broca, and nucleus basalis), dorsal hippocampal CA1, basolateral amygdala (BLA), and central amygdala (CeA) using QuPath software (version 0.7.0; Bankhead et al., 2017). Regions of interest (ROIs) were delineated according to the mouse brain atlas (Paxinos and Franklin, 2008), using consistent anatomical landmarks and anterior–posterior coordinates across animals (PL/IL/DP: AP +1.98 to +1.54 mm; BF: AP +0.50 to –0.10 mm; dCA1: AP –1.82 to –2.18 mm; BLA/CeA: AP –1.34 to –1.82 mm relative to Bregma). For each animal, 3-4 sections separated by approximately 150 µm were analyzed for each region. ROIs were quantified bilaterally, and values from the two hemispheres were treated separately. ROI delineation and cell quantification were performed by an experimenter blinded to sex and WN-intensity condition.

Cell detection was performed on the DAPI channel using the built-in watershed cell detection algorithm with the following parameters: requested pixel size, 0.5 µm; background radius, 8.0 µm (with background reconstruction); Gaussian sigma, 1.5 µm; nucleus area, 10-400 µm^2^; intensity threshold, 100 A.U. (12-bit images); cell expansion, 5.0 µm. c-Fos positivity was detected when their mean cellular c-Fos intensity exceeded 125.75 A.U. This threshold was set empirically, validated against manual counts by a blinded observer on a subset of sections, and applied uniformly to all sections, which were acquired with identical imaging settings. c-Fos-positive cell counts were divided by the corresponding ROI area and expressed as cells/mm^2^. Section-level densities were averaged to produce one value per animal for each region, with the individual animal serving as the unit of statistical analysis. Sections with tissue damage, incomplete staining, or imaging artifacts were excluded according to predefined criteria.

### Statistical Analysis

Statistical analyses were performed using GraphPad Prism (version 11.0.2; GraphPad Software Inc., San Diego, CA, USA). The individual animal was the experimental unit, and all tests were two-sided with statistical significance defined as *p* < 0.05. Normality was tested before model selection using the Shapiro-Wilk test. No data were excluded as outliers. One 75 dB female mouse underwent F2 conditioning, but its behavioral recording was unavailable because of an acquisition error. Its usable recordings from other sessions were retained. Data are presented as individual values with mean ± SEM for parametric analyses or median and interquartile range, and minimum and maximum values for nonparametric analyses. Exact p values are reported except when p<0.0001.

Within each WN-intensity condition, session-level freezing, flight score, speed, and escape jumps during acquisition were analyzed using mixed-effects models fitted by restricted maximum likelihood (REML), with session (Habituation, F1, and F2) as repeated-measures factor and sex as a between-subjects factor. Mouse identity was included as the repeated subject, the Geisser-Greenhouse correction was applied to the three-level session factor, and significant effects were followed by Šídák-corrected comparisons. Recall measures were analyzed within each intensity condition using corresponding mixed-effects models with recall context (Rn and Rt sessions) as the repeated-measures factor and sex as the between-subjects factor.

To test whether behavioral responses differed across WN intensities, F2, Rn, and Rt outcomes were analyzed separately using two-way ANOVA with WN intensity and sex as between-subjects factors. Significant intensity x sex interactions were followed by Tukey’s test adjusted for multiple comparisons. In the absence of an interaction, significant main effects were interpreted using pooled comparisons where appropriate. The context dependence of recall freezing was additionally evaluated using a three-way mixed ANOVA with recall session as a within-subject factor and WN intensity and sex as between-subjects factors. Because neutral-context recall always preceded threat-context recall, context was confounded with testing day and order in this analysis. Post-hoc intensity is reported only when the intensity × sex interaction (within-sex comparisons) or intensity main effect (pooled comparisons) reached significance.

Generalization was assessed by comparing freezing to the conditioned tone and the novel 3 kHz tone, and by one-sample Wilcoxon tests of the freezing difference (ΔFreezing = novel − conditioned) against zero within each cell. Additional measurement was computed as sensory generalization index, GI = (Freezing_3KHz − Freezing_BL)/(Freezing_CS tone − Freezing_BL), where Freezing_BL is the mean percentage of freezing during the 10 s immediately preceding the 3 kHz tone. A GI of 0 indicates that the novel tone evoked no more freezing than baseline (complete discrimination) and 1 indicates that it evoked as much freezing as the conditioned tone (complete generalization).

For c-Fos analysis, cell density in each region was analyzed using Kruskal-Wallis test followed by Dunn’s multiple comparisons test. The effect of sex within each intensity was tested per region using Mann-Whitney comparisons test, and the effect of WN intensity within each sex was tested per region using the Kruskal-Wallis test adjusted with Dunn’s multiple comparisons test.

## Results

### White noise intensity differentially shapes the acquisition of conditioned freezing and flight

To determine how the intensity of the threat-predictive cue shapes defensive behavior, we conditioned independent cohorts of mice with an SCS in which the 7.5 kHz tone was held at a fixed intensity and the WN component was presented at 40, 75, or 90 dB (**Figure 1A-C**). Tone-evoked freezing increased across conditioning at all three WN intensities (**Figure 1D, F, H**). Freezing during F2 also increased with the WN intensity used during training, rising from 40 to 75 dB and reaching similar levels in the 75 and 90 dB groups. Across intensities, neither the main effect of sex nor the intensity x sex interaction reached significance for F2 freezing. Within the 90 dB cohort, however, females displayed greater freezing than males across conditioning sessions, although the session x sex interaction was not significant. Thus, the 90 dB effect did not reflect a general sex difference in freezing acquisition across intensities.

WN-evoked flight increased across conditioning at all three intensities (**Figure 1E, G, I**, *left panels*), but the magnitude of flight during F2 depended on both intensity and sex (**Figure 1E, G, I**, *right panels*). In males, flight followed an inverted-U-shaped intensity-response function, with greater flight at 75 dB than at either 40 or 90 dB. Flight did not differ significantly across intensities in females. Direct comparisons between the sexes revealed greater flight in males at 75 dB but greater flight in females at 90 dB (**Figure 1G, I**). Separate within-intensity analysis similarly identified session x sex interactions at 75 and 90 dB, indicating that these sex differences emerged across conditioning.

Defensive responses remained temporally organized within the SCS. Freezing during the WN was minimal at all intensities, including 75 and 90 dB, where the WN instead evoked flight. Conversely, flight scores during the tone remained substantially lower than during the WN (**Supplementary Figure 1**). Analyses of the component measures indicated that the sex- and intensity-dependent differences in flight were driven primarily by escape jumping, with smaller differences in locomotor speed (**Supplementary Figure 2**).

Together, these results show that increasing the WN intensity used during conditioning strengthened the subsequent tone-evoked freezing but reorganized active defensive behavior in a sex-dependent and nonmonotonic manner. Flight in males was greatest at 75 dB, whereas females exceeded males at 90 dB.

### Training intensity and sex shape recall freezing, whereas flight remains near baseline

We next tested whether the intensity- and sex-dependent behavioral patterns persisted during nonreinforced recall. Mice were presented with the SCS in the neutral context (Context B; Rn, Day 4) and subsequently in the threat context (Context A; Rt, Day 5; **Figure 2A**). Tone-evoked freezing was observed in both contexts across all three intensity groups (**Figure 2B, D, F**). In the 75 dB group, freezing was greater in the threat context than in the neutral context (**Figure 2D**), whereas no significant context difference was detected in the 40 dB and 90 dB groups (**Figure 2B, D**). Sex differences were detected only following conditioning with 90 dB WN; females displayed greater tone-evoked freezing than males in both the neutral and threat contexts (**Figure 2D**, Rn, and Rt). By contrast, WN-evoked freezing remained minimal during recall across all groups, indicating that the WN did not elicit a robust conditioning freezing response (**Supplementary Figure 3**).

**Figure 2.**
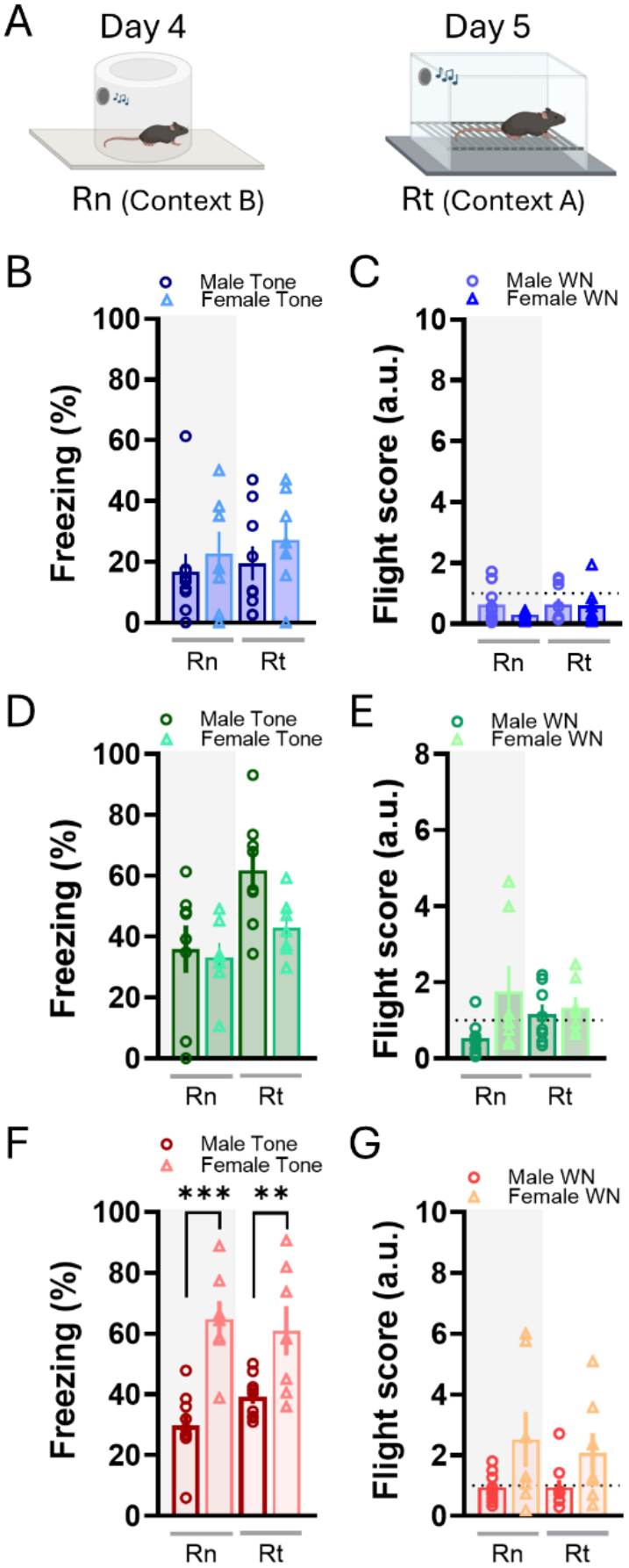
Conditioned freezing during recall is modulated by white noise intensity with greater freezing in females. **(A)** Recall sessions: neutral context (Context B; Rn, Day 4) and threat context (Context A; Rt, Day 5). **(B-G)** Per-session means for freezing to the tone **(B, D, F)** and flight to the WN **(C, E, G)** during recall in the 40 dB **(B, C)**, 75 dB **(D, E)**, and 90 dB **(F, G)** cohorts (male vs female); (flight score baseline ≈ 1.0, dotted line). Tone-evoked freezing was retrieved in both contexts and scaled with the WN intensity used during training (two-way ANOVA, intensity main effect: Rn F (2, 41) = 9.93, p = 0.0003; Rt F (2, 41) = 16.52, p < 0.0001). At 75 dB, freezing was greater in the threat than the neutral context (context effect, Rt > Rn, F (1, 25) = 7.44, p = 0.011), with no significant context difference in the 40 or 90 dB groups. In the 90 dB cohort, females froze more than males in both contexts (Rn, p < 0.0001; Rt, p = 0.0018). WN-evoked freezing remained minimal throughout recall in all groups (Supplementary Figure 3). Across both contexts, a three-way ANOVA (context × sex × intensity; n = 47) revealed main effects of intensity (F (2, 41) = 23.45, p < 0.0001), sex (F (1, 41) = 6.51, p = 0.015), and context (F (1, 41) = 6.29, p = 0.016), and an intensity × sex interaction (F (2, 41) = 11.21, p = 0.0001), but no context × sex interaction (F (1, 41) = 2.29, p = 0.14) and no three-way interaction (F (2, 41) = 0.86, p = 0.43). Data are mean ± SEM; *p < 0.05, **p < 0.01, ***p < 0.001.

Analysis across both recall contexts confirmed main effects of WN intensity, sex, and context, as well as an intensity x sex interaction. However, neither the context x sex interaction nor the context x intensity x sex interaction was significant. Thus, the greater recall freezing observed in females depended on the WN intensity used during conditioning and was most evident at 90 dB, but it was not specific to either recall context.

Flight scores remained near baseline during recall in both the neutral and threat contexts (**Figure 2E-G**). The component measures of flight, including locomotor speed and escape jumping, were similarly low (**Supplementary Figure 4**). Thus, nonreinforced recall produced robust tone-evoked freezing but did not robustly re-engage the flight response expressed during conditioning.

### White noise intensity produces sex-dependent response functions for freezing and flight

We next compared defensive responses directly across WN intensity groups (**Figure 3**). During recall in the neutral context, tone-evoked freezing showed an intensity x sex interaction. Females conditioned with the 90 dB WN froze more than females conditioned with either the 40 dB WN or the 75 dB WN, whereas freezing did not differ across intensities in males (**Figure 3A**). In the threat context, freezing also showed an intensity x sex interaction and increased with WN intensity in both sexes (main effect of intensity, **Figure 3B**). There was no overall main effect of sex in the threat context.

**Figure 3.**
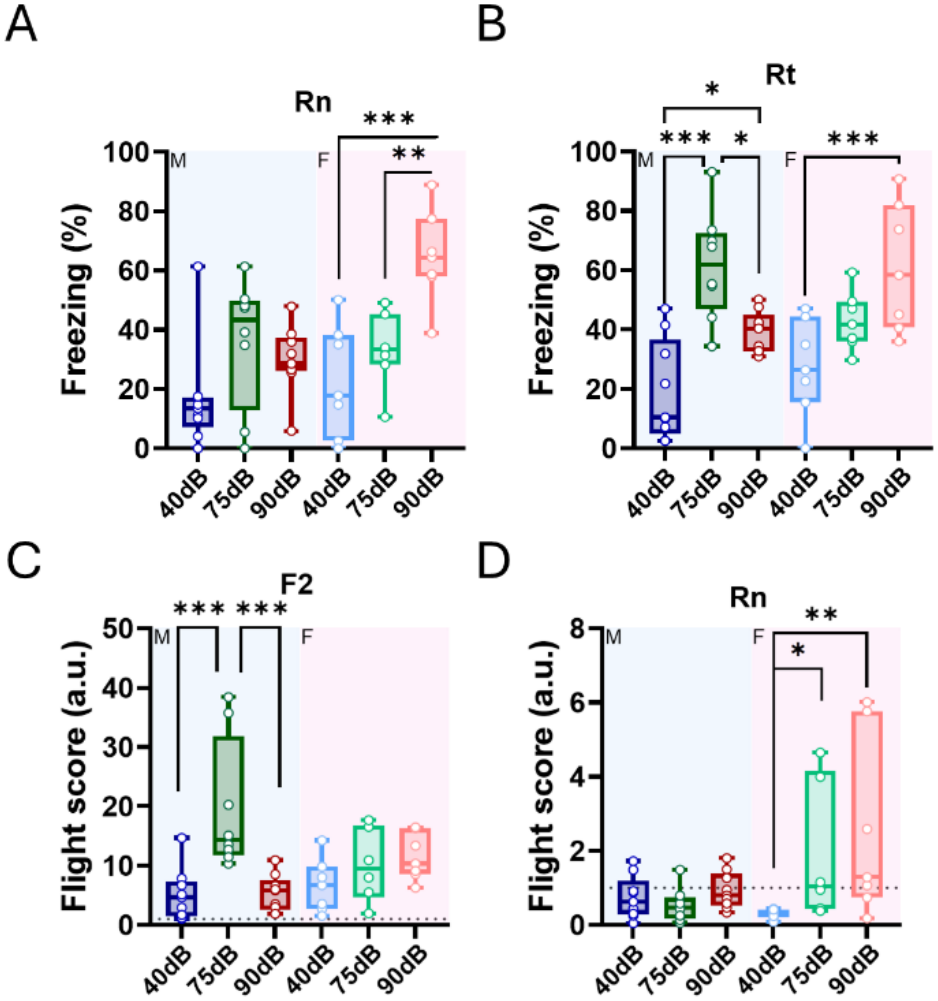
Threat intensity interacts with sex to gate flight escalation and recall freezing. **(A)** Freezing to the tone in the neutral context (Context B; Rn) by intensity and sex. **(B)** Freezing to the tone in the threat context (Context A; Rt) by intensity and sex. **(C)** Flight score at F2 (Context A) by intensity and sex. **(D)** Flight score in the neutral context (Context B; Rn) by intensity and sex. Brackets show within-sex comparisons across intensity. Freezing scaled with the WN intensity used during training in both contexts, and intensity interacted with sex in every measure (intensity × sex: Rn freezing F (2,41) = 6.087, p = 0.0048; Rt freezing F (2,41) = 6.54, p = 0.0034; F2 flight F (2,40) = 6.28, p = 0.0042). In the neutral context (A), the intensity escalation of freezing was female-specific (Tukey within females, 40 vs 90 dB p < 0.001, 75 vs 90 dB p = 0.0029; males n.s.). In the threat context (B), freezing increased with intensity in both sexes (intensity main effect F (2,41) = 16.52, p < 0.0001) with no overall sex difference (sex F (1,41) = 0.659, p = 0.42). Flight at F2 (C) followed an inverted-U in males, peaking at 75 dB (Tukey, 40 vs 75 dB and 75 vs 90 dB both p < 0.001), with no significant intensity dependence in females, producing a crossover (males > females at 75 dB, females > males at 90 dB). Neutral-context flight (D) also showed an intensity × sex interaction (F (2,40) = 3.55, p = 0.0379), with higher scores in 75 and 90 dB than 40 dB females (Tukey within females) and no effect in males. Box = interquartile range, line = median, whiskers = min–max; points = individual mice. *p < 0.05, **p < 0.01, ***p < 0.001.

The intensity-response function for flight during F2 differed markedly between the sexes (intensity × sex interaction, **Figure 3C**). Males displayed an inverted U-shaped response, with greater flight at 75 dB than at either 40 or 90 dB. In contrast, flight did not differ significantly across WN intensities in females.

Although flight scores were substantially lower during recall than during conditioning, flight in the neutral context also depended on intensity and sex (intensity x sex interaction, **Figure 3D**). Females conditioned with the 75 or 90 dB WN displayed greater flight scores than females conditioned with the 40 dB WN, whereas no intensity-dependent differences were detected in males. Inspection of the individual values indicated that this effect was not uniform across females but was driven by a subset of animals that expressed flight during neutral-context recall.

Together, these results demonstrate that males and females exhibit distinctive defensive intensity-response functions. Males showed maximal flight during conditioning at the intermediate WN intensity, whereas high-intensity conditioning produced the strongest recall freezing and increased neutral context flight in females.

### White noise intensity shapes tone discrimination without a sex difference

To test for potential intensity-dependent effects on stimulus generalization, we presented a novel 3 kHz tone at the end of the recall in threat-context (Context A) session and compared freezing to this novel stimulus with freezing to the conditioned 7.5 kHz tone (**Figure 4A**). The direction of the change depended on training intensity. Mice conditioned at 40 dB increased their freezing to the novel tone rather than decreasing it, whereas mice conditioned at 75 and 90 dB showed reduced freezing to the novel tone (two-way ANOVA: intensity effect on ΔFreezing, *p* = 0.002; **Figure 4B–E**). Males in the 75 dB group showed a significant reduction in freezing to the novel tone relative to the conditioned tone (ΔFreezing median ≈ −39; one-sample Wilcoxon *p* = 0.008), whereas no other group differed significantly from zero, and neither the sex main effect nor the intensity × sex interaction on ΔFreezing was significant (both *p* = 0.37). To express these changes independently of each animal’s overall conditioning strength, we computed a sensory generalization index (see Methods), in which 0 indicates that the novel tone evoked no more freezing than baseline (complete discrimination) and 1 indicates that it evoked as much freezing as the conditioned tone (complete generalization). Values for the 40 dB cohort are displayed for comparison with the ΔFreezing analysis but are not statistically tested because conditioned responses are near baseline in this group, driving the denominator toward zero and inflating the index. For the 75 and 90 dB cohorts, GI values were [0.3258 ± 0.1471 for males; 0.6590 ± 0.1913 for females] at 75 dB and [0.6823 ± 0.2938 for males; 0.9041 ± 0.3714 for females] at 90 dB (mean ± SEM), consistent with the ΔFreezing analysis. Because the index is a ratio sensitive to small denominators, one-sample comparisons against 0 and 1 are used to characterize each group rather than to support between-group inference (**Figure 4F**).

**Figure 4.**
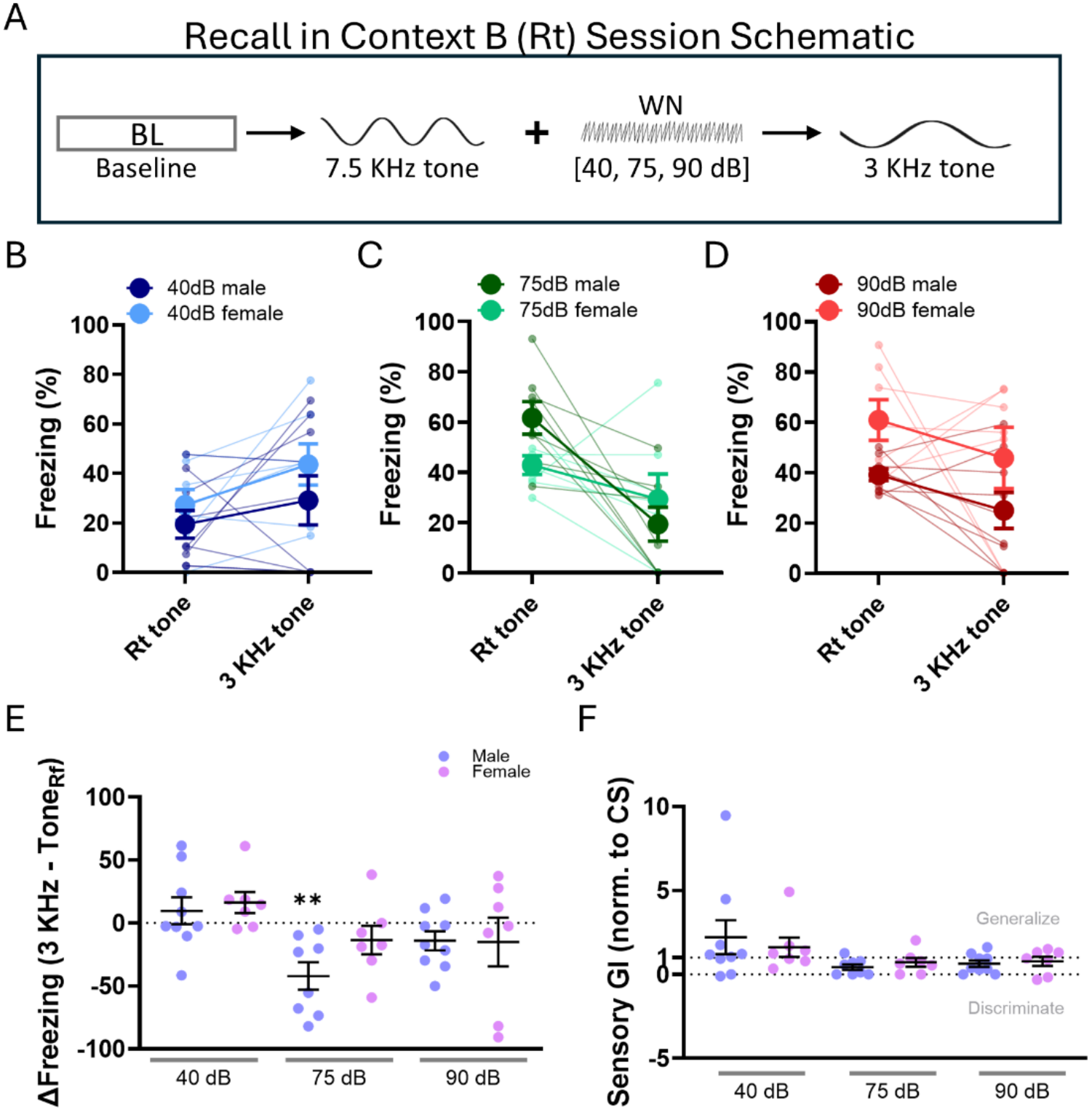
White noise intensity shapes discrimination of a novel tone, with reliable discrimination at 75 dB. **(A)** Probe structure at the end of threat-context recall (Context A; Rt): baseline → conditioned 7.5 kHz tone → WN → novel 3 kHz tone. **(B-D)** Per-animal freezing to the conditioned tone versus the novel 3 kHz tone for the 40 **(B)**, 75 **(C)**, and 90 dB **(D)** cohorts (male/female; bold lines = group mean ± SEM). **(E)** ΔFreezing (novel − conditioned) by intensity and sex. **(F)** Sensory generalization index (GI; see Methods), where 0 indicates complete discrimination and 1 complete generalization (dotted lines). Freezing increased to the novel tone at 40 dB and decreased at 75 and 90 dB (two-way ANOVA on ΔFreezing, intensity effect F (2,41) = 7.52, p = 0.0016, with no sex effect (F (1,41) = 0.82, p = 0.3706) or intensity × sex interaction (F (2,41) = 1.02, p = 0.3667). Only 75 dB males showed a significant reduction relative to the conditioned tone (one-sample Wilcoxon vs 0, median -39.25, p = 0.0078). GI values (mean ± SEM) were 2.08 ± 1.03 (males) and 1.62 ± 0.57 (females) at 40 dB, 0.43 ± 0.16 (males) and 0.71 ± 0.26 (females) at 75 dB, and 0.63 ± 0.19 (males) and 0.78 ± 0.27 (females) at 90 dB. Values above 1 at 40 dB reflect greater freezing to the novel tone than to the conditioned tone (over-generalization). One-sample comparisons against 0 and 1 characterize each group and are not used for between-group inference. Data are mean ± SEM. *p < 0.05, **p < 0.01, ***p < 0.001.

### Forebrain c-Fos expression differs across sex and white noise intensity conditions

To determine whether the behavioral differences were accompanied by distinct patterns of regional activity, we quantified c-Fos-positive cell density in a subset of mice from each behavioral group 90 min after threat-context recall. Seven forebrain regions were examined: the infralimbic cortex, prelimbic cortex, dorsal peduncular cortex, basal forebrain, dorsal hippocampal CA1, basolateral amygdala, and central amygdala (**Figures 5 and 6**).

**Figure 5.**
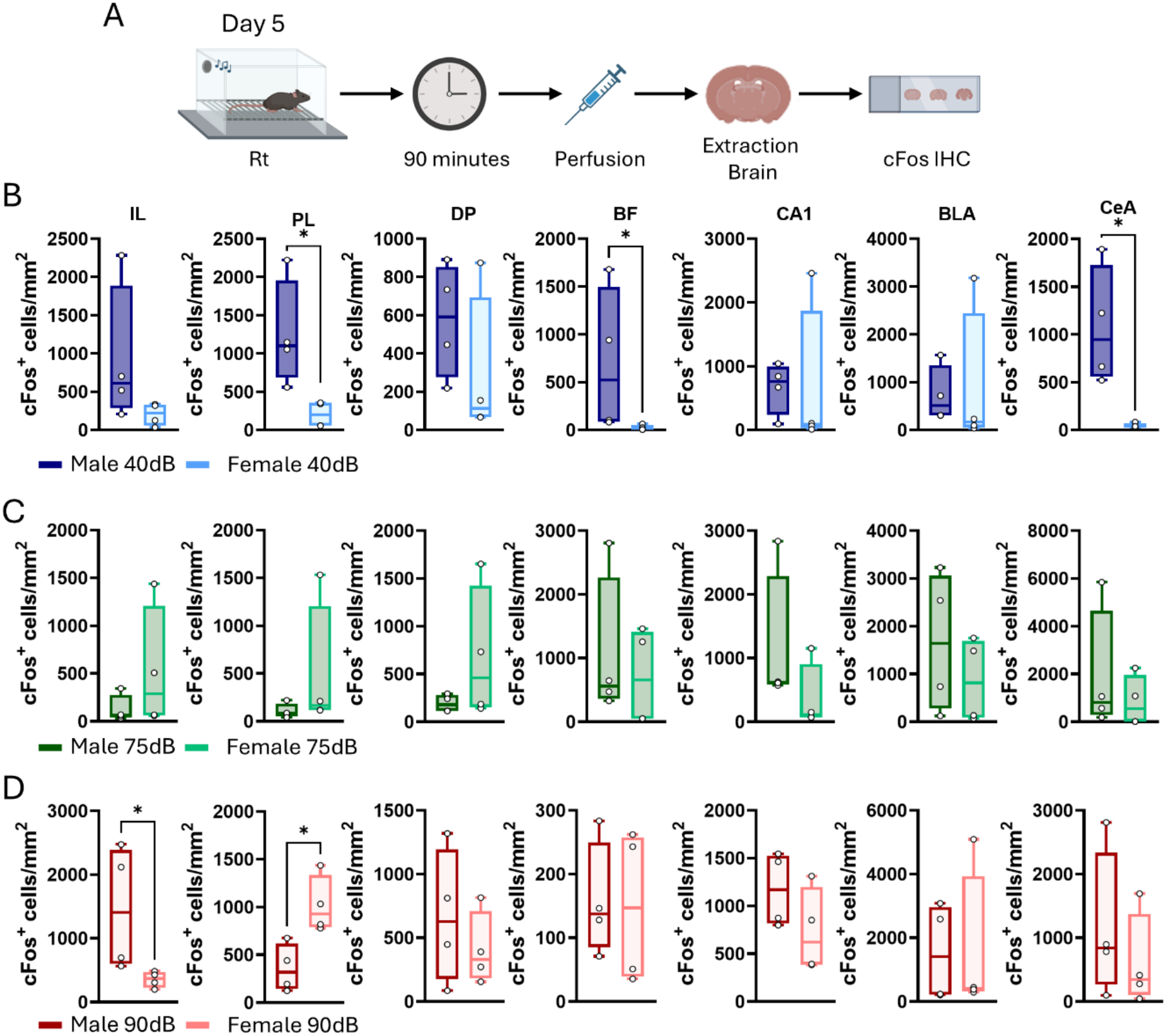
Sex differences in forebrain c-Fos recruitment depend on white noise intensity, with a reversal in prelimbic cortex. **(A)** Tissue-collection timeline: 90 min after the Day 5 threat-context session (Context A; Rt), mice were perfused and brains processed for c-Fos immunohistochemistry. **(B)** c-Fos⁺ cell density (cells/mm^2^) compared between males and females for all seven regions within 40 dB, **(C)** 75 dB, **(D)** 90 dB intensity group. At 40 dB, males showed higher density than females in PL (median 1102 vs 200.7 cells/mm^2^, p = 0.028) and BF (522.5 vs 15.61, p = 0.028), and CeA (944.9 vs 38.59, p = 0.028). At 75 dB, no region differed between the sexes (all p > 0.19). At 90 dB, males exceeded females in IL (1407 vs 368, p = 0.028) whereas females exceeded males in PL (925.7 vs 317.2, p = 0.028). Comparisons used the Mann–Whitney test with the individual mouse as the unit of analysis. Box = interquartile range, line = median, whiskers = min–max; points = individual mice. *p < 0.05, **p < 0.01, ***p < 0.001.

**Figure 6.**
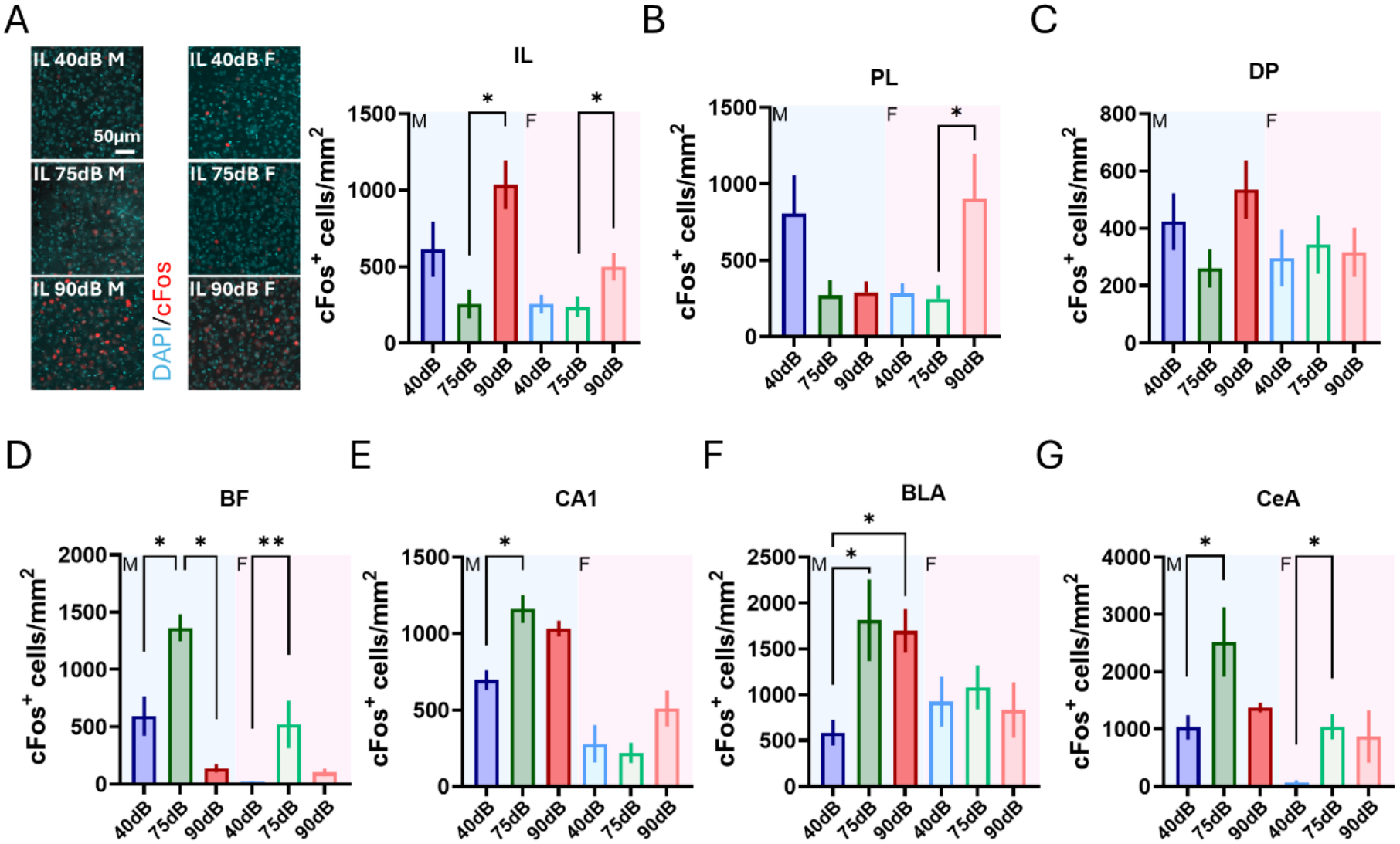
Forebrain c-Fos recruitment after threat-context recall differs with white noise intensity within each sex. **(A, left)** Representative images of IL (DAPI, cyan; c-Fos, red) for male (left) and female (right) mice at each intensity, scale bar 50 µm. **(A, right-G)** c-Fos cell density (cells/mm^2^) by intensity and sex in infralimbic cortex (IL; A, right), prelimbic cortex (PL; **B**), dorsal peduncular cortex (DP; **C**), basal forebrain (BF; **D**), dorsal hippocampal CA1 **(E)**, basolateral amygdala (BLA; **F**), and central amygdala (CeA; **G**). In males, c-Fos density differed across intensity in BF (H (2) = 9.72, p = 0.0026), CA1 (H (2) = 9.86, p = 0.0007), BLA (H (2) = 8.64, p = 0.005), CeA (H (2) = 6.67, p = 0.025), and IL (H (2) = 7.59, p = 0.0125), with density highest in the 75 dB group in BF, CA1, BLA, and CeA. In females, density differed across intensity in BF (H (2) = 10.44, p = 0.002), CeA (H (2) = 7.58, p = 0.014), PL (H (2) = 6.92, p = 0.024), and IL (H (2) = 5.80, p = 0.048), with the highest prefrontal (PL, IL) density in the 90 dB group. DP did not differ across intensity in either sex (both p > 0.06). Significant Dunn’s comparisons are indicated on the panels. Data are mean ± SEM. *p < 0.05, **p < 0.01, ***p < 0.001.

We first compared males and females within each WN intensity condition (**Figure 5**). In the 40 dB group, males displayed greater c-Fos density than females in the prelimbic cortex, basal forebrain, and central amygdala (**Figure 5B**). No sex differences were detected in the 75 dB group (**Figure 5C**). In the 90 dB group, males displayed greater c-Fos-positive density than females in the infralimbic cortex, whereas females displayed greater density than males in the prelimbic cortex (**Figure 5D**). No significant differences were detected in the remaining regions.

We next examined the effect of WN intensity separately within each sex (**Figure 6**). In males, significant intensity-dependent differences were detected in the infralimbic cortex, basal forebrain, dorsal CA1, basolateral amygdala, and central amygdala. The 75 dB group generally displayed greater c-Fos positive cell density in the basal forebrain, dorsal CA1, basolateral amygdala, and central amygdala than one or both of the other intensity groups.

In females, significant intensity-dependent differences were detected in the infralimbic cortex, prelimbic cortex, basal forebrain, and central amygdala. Prefrontal c-Fos-positive cell density was greatest in the 90 dB group, whereas basal forebrain and central amygdala density was greatest in the 75 dB group. The dorsal peduncular cortex did not differ significantly across intensities in either sex.

Together, these results identify distinct regional patterns of c-Fos expression across WN intensity and sex conditions. The 75 dB condition was associated primarily with greater amygdala, basal forebrain, and hippocampal expression in males, whereas the 90 dB condition was associated with greater prefrontal expression in females.

## Discussion

By holding the tone component of the SCS constant and varying only the intensity of the white noise, we isolated the contribution of threat-cue intensity to the selection of defensive behavior. Four findings stand out. First, intensity is a gradual determinant of defensive responding: louder WN produced more conditioned freezing and, up to a point, more flight, and it continued to scale freezing at recall. Second, intensity and sex interact in a specific and unexpected way. The intensity that maximized active escape differed between the sexes, producing an inverted-U in males that peaked at 75 dB and, a flatter, high-intensity leaning profile in females, so that the two sexes reversed their rank order of flight between 75 and 90 dB. Third, sex also shaped the passive response: females showed greater recall freezing than males, an effect that grew with intensity. Fourth, forebrain c-Fos recruitment following recall was organized along the same intensity- and sex-specific lines as the behavior.

### White noise intensity as a determinant of defensive strategy

The intensity dependence we observe supports the view that the sensory salience of the WN, and not merely its temporal position relative to the shock, governs the freeze-to-flight transition (Hersman et al., 2020). Whereas earlier work manipulated sound pressure level within a single test or emphasized salience-driven responses with limited conditioning (Hersman et al., 2020; Furuyama et al., 2023), we varied intensity across separate, fully conditioned cohorts, which allowed the learned response to develop at each intensity and revealed a graded scaling of both defensive strategies. This fits neatly within the predatory imminence escalation, in which a more salient, more threatening cue is treated as reflecting a closer danger and biases behavior toward circa-strike escape (Perusini and Fanselow, 2015; Fanselow et al., 2019). It is also consistent with the recent dissection of associative and non-associative contributions to the SCS ethogram, which found that salience and sensitization support defensive responsiveness but that the learned WN–shock association is required for robust flight (Le et al., 2024). We observed that flight emerged and scaled only after conditioning, and the low-intensity cohort, which acquired little cue-specific fear, failed to discriminate a novel tone. One twist is that the male flight profile was non-monotonic, declining from 75 to 90 dB. The drop at the highest intensity may reflect a shift toward a different circa-strike response mode at very high salience, or a ceiling on the specific escape behavior we scored, and it will be worth resolving with finer ethological measurement.

### Sex differences in defensive state selection

Prior work in the SCS and related paradigms has reported that females may freeze more than males and can favor active responses such as darting under some conditions (Gruene et al., 2015; Borkar et al., 2020). Our data suggest that sex changes the mapping from stimulus intensity to defensive strategy. For flight, males and females were tuned to different intensities, which means that whether a sex difference is detected, and in which direction, depends on the intensity tested; a single-intensity design would have reported either “males flee more” or “females flee more” depending on the level chosen. Females showed an intensity-dependent tendency toward the freezing response. We initially suspected this tendency was specific to the neutral context, because the sex effect was significant in the neutral-context analysis and absent from the threat-context analysis. The three-way ANOVA did not support that interpretation because there was no context × sex interaction. This is a useful cautionary result, and we report it as such rather than claiming a context-specific dissociation. The practical implication is that because males and females can react differently to threat, studies on defensive behavior should include mixed-sex designs and measure how each respond to different levels of threat.

### Stimulus generalization

Discrimination between the conditioned tone and a novel tone emerged only at the higher WN intensities, and reliably only in 75 dB males, while the low-intensity cohort increased responding to the novel cue. This pattern links cue-specific learning to the intensity of training: animals that learned a strong, salient association were able to discriminate, whereas animals trained with a weak cue generalized or responded non-specifically. Overgeneralization of learned fear is a translationally salient feature of trauma- and anxiety-related disorders, and the observation that it tracks the intensity of training, rather than being fixed, may be relevant to how the strength of an aversive experience shapes later specificity.

### Brain activity patterns reflect intensity- and sex-dependent defense

The exploratory c-Fos mapping identified potential neural substrates important for the observed behavior. There was a sex difference in c-Fos within the prelimbic cortex: males showed higher prelimbic recruitment than females after training at 40 dB, whereas females showed higher recruitment than males after training at 90 dB. The direction of this reversal matches the behavior, since 90 dB is the intensity at which females expressed their greatest conditioned freezing at recall and their highest flight during conditioning. The prelimbic cortex is a well-established driver of conditioned freezing and of the sustained expression of learned fear (Corcoran and Quirk, 2007;

Burgos-Robles et al., 2009) and a shift of prelimbic engagement toward high-intensity training in females offers a plausible substrate for the intensity-dependent female freezing bias reported here. Greater c-Fos activation in the male infralimbic cortex at 90 dB is notable given the role commonly assigned to infralimbic cortex in suppressing conditioned fear (Milad and Quirk, 2002; Sierra-Mercado et al., 2011), and is consistent with stronger regulatory engagement associated with lower levels of freezing behavior.

The within-sex intensity comparisons showed increased c-Fos in subcortical areas of males, notably the basal forebrain and the amygdala, at the 75 dB intensity where male flight peaked, and increased counts in female prefrontal cortex at 90 dB. This suggests that males and females may use different brain circuits to drive the same defensive actions, relying more on subcortical areas in males, and prefrontal areas in females.

This is compatible with the established circuit architecture of the SCS paradigm, in which the central amygdala contains the competitive microcircuit that mediates between freezing and flight (Fadok et al., 2017; Le et al., 2026) and flight is promoted by a top-down projection from the dorsal peduncular cortex to the central amygdala (Borkar et al., 2024). The absence of intensity dependence in the dorsal peduncular cortex is remarkable given that causal role and may reflect the fact that tissue was collected after recall, when flight had returned to baseline, rather than during conditioning when flight was expressed.

These interpretations carry clear limits. c-Fos is an indirect, temporally restricted marker of neuronal activation collected at a single post-recall time point and correlational recruitment does not establish necessity. The real value of this map is that it highlights specific regions, especially the prelimbic cortex, for future cell-type and causal experiments to test how the brain selects defensive behaviors across different sexes and threat levels.

## Limitations and future directions

Several limitations temper these conclusions. Intensity was switched across independent cohorts rather than within animals, so between-cohort variability contributes to the group comparisons, although the counterbalanced, fully conditioned design mitigates this. Footshock intensity was fixed, so we cannot separate cue intensity from overall intensity of training. Estrous cycle stage was not monitored in females. Although cycle stage does not generally increase variability in female mice (Prendergast et al., 2014), ovarian hormones can modulate fear expression, and we cannot exclude that cycle stage contributed to the sex differences observed here, including the subset of females that expressed flight during neutral-context recall.

Finally, our flight measurements capture a particular escape strategy and may not fully represent the male profile at the highest intensity. Future work combining parametric intensity manipulation with cell-type specificity recording and causal circuit tools, and with a broader ethological description of the response, will be needed to establish how threat-cue intensity is transformed into a selected defensive state, and why that transformation differs between the sexes.

## Conclusion

Defining threat-cue intensity within the conditioned-flight framework shows that the loudness of a threat-predictive cue is a gradual determinant of whether an animal freezes or flees, and that this determinant is read out differently by males and females. Forebrain c-Fos recruitment after recall follows the same intensity- and sex-specific organization, with subcortical recruitment tracking the male flight strategy and prefrontal recruitment tracking the female one. Together these results identify stimulus intensity and biological sex as interacting factors in the selection of defensive strategies and distinguish specific forebrain connections that can be tested causally to decipher how emotional state transitions are shaped by the salience of danger.

## Statements

### Data availability statement

The original contributions presented in the study are included in the article/supplementary material, further inquiries can be directed to the corresponding authors.

### Ethics statement

All animal procedures were carried out following institutional guidelines and were approved by the Tulane University Institutional Animal Care and Use Committee.

### Author contributions

Y.S.: Formal analysis, Investigation, Methodology, Software, Validation, Visualization, Writing – original draft, Writing – review & editing. J-A.N.P.: Conceptualization, Data curation, Formal analysis, Investigation, Methodology, Software, Validation, Visualization, Writing – original draft, Writing – review & editing. J.P.F.: Conceptualization, Validation, Visualization, Funding acquisition, Project administration, Writing – review & editing.

