## Supplementary Figures 1-4 for "White noise intensity and sex interact to shape conditioned freezing and flight in mice"


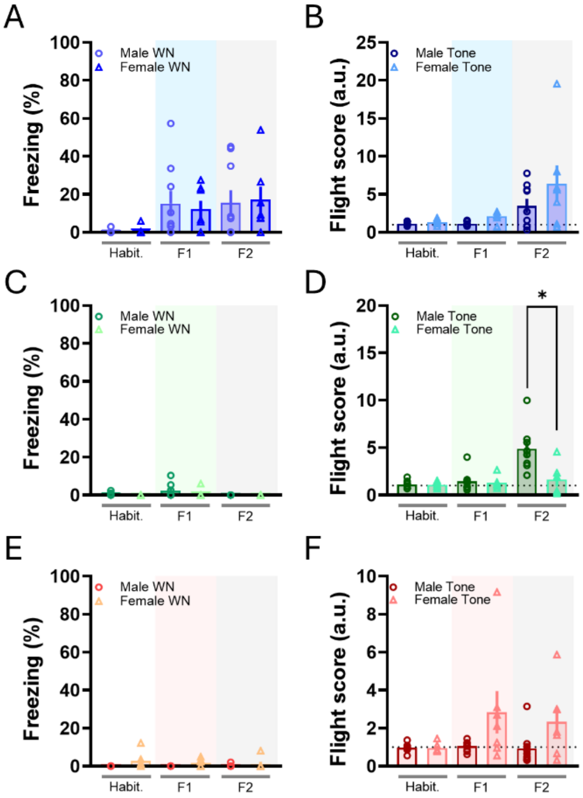


**Supplementary Figure 1. Crossed control measures during conditioning.** Freezing to the WN (A, C, E) and flight to the tone (B, D, F) across Habituation, F1, and F2 for the 40 **(A, B)**, 75 **(C, D)**, and 90 dB **(E, F)** cohorts (male vs female), confirming response specificity. Flight to the tone differed by sex at F2 at 75 dB (session × sex interaction $F (1.29, 24.65) = 6.522$, $p = 0.011$; F2 male vs female $p = 0.012$). Data are mean ± SEM. $*p < 0.05$, $**p < 0.01$, $***p < 0.001$.

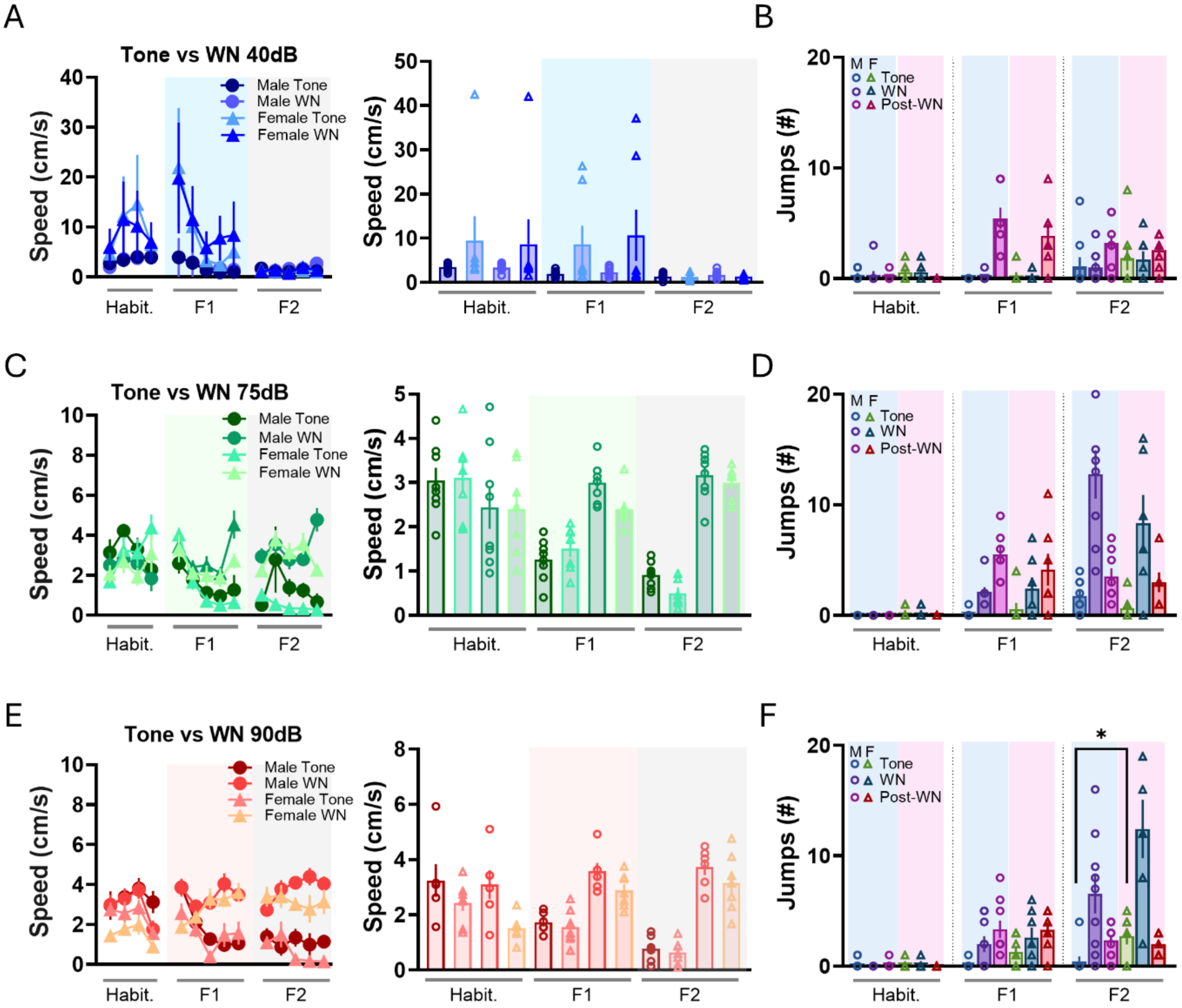


**Supplementary Figure 2. Component locomotor measures during conditioning.** Speed (cm/s; time course A, C, E left panels, and per-session mean; A, C, E right panels) and escape jumps (number; tone, WN, post-WN epochs; B, D, F) across Habituation, F1, and F2 for the 40 (A, B), 75 (C, D), and 90 dB (E, F) cohorts (male/female; M and F in blue and pink shadows respectively). Number of jumps to the tone differed by sex at F2 at 90 dB (session × sex interaction $F (1.647, 23.06) = 5.661$, $p = 0.013$; F2 male vs female $p = 0.025$). Data are mean ± SEM. *$p < 0.05$, **$p < 0.01$, ***$p < 0.001$.

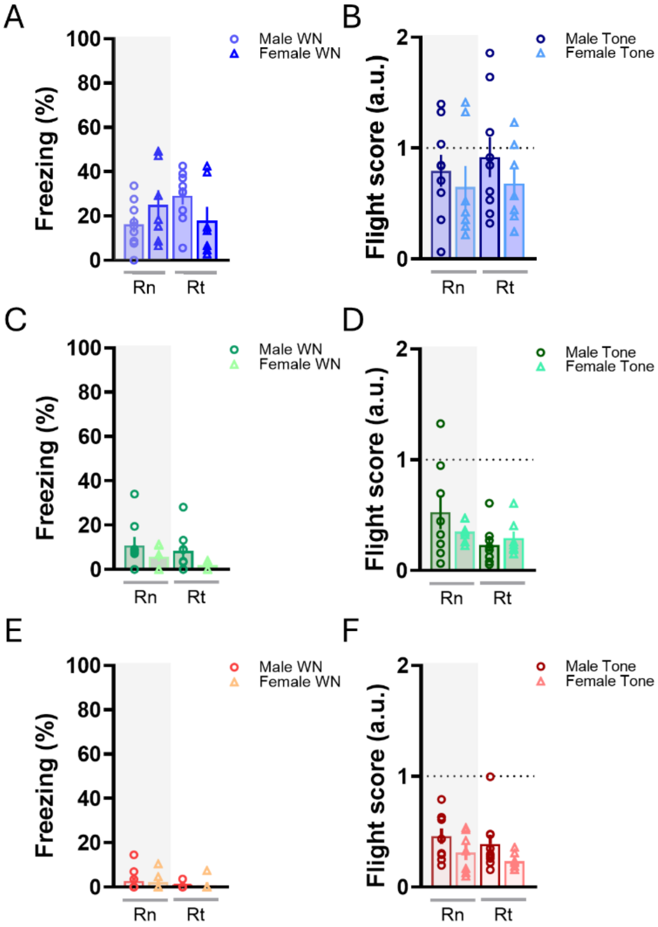


**Supplementary Figure 3. Crossed control measures at recall.** Freezing to the WN period (A, C, E) and flight to the tone period (B, D, F) at Rn and Rt for the 40 **(A, B)**, 75 **(C, D)**, and 90 dB **(E, F)** cohorts (male vs female). Both measures remained near baseline across all groups and contexts, with no consistent effect of intensity, sex, or context, confirming that conditioned freezing was driven by the tone and flight by the WN. Data are mean ± SEM.

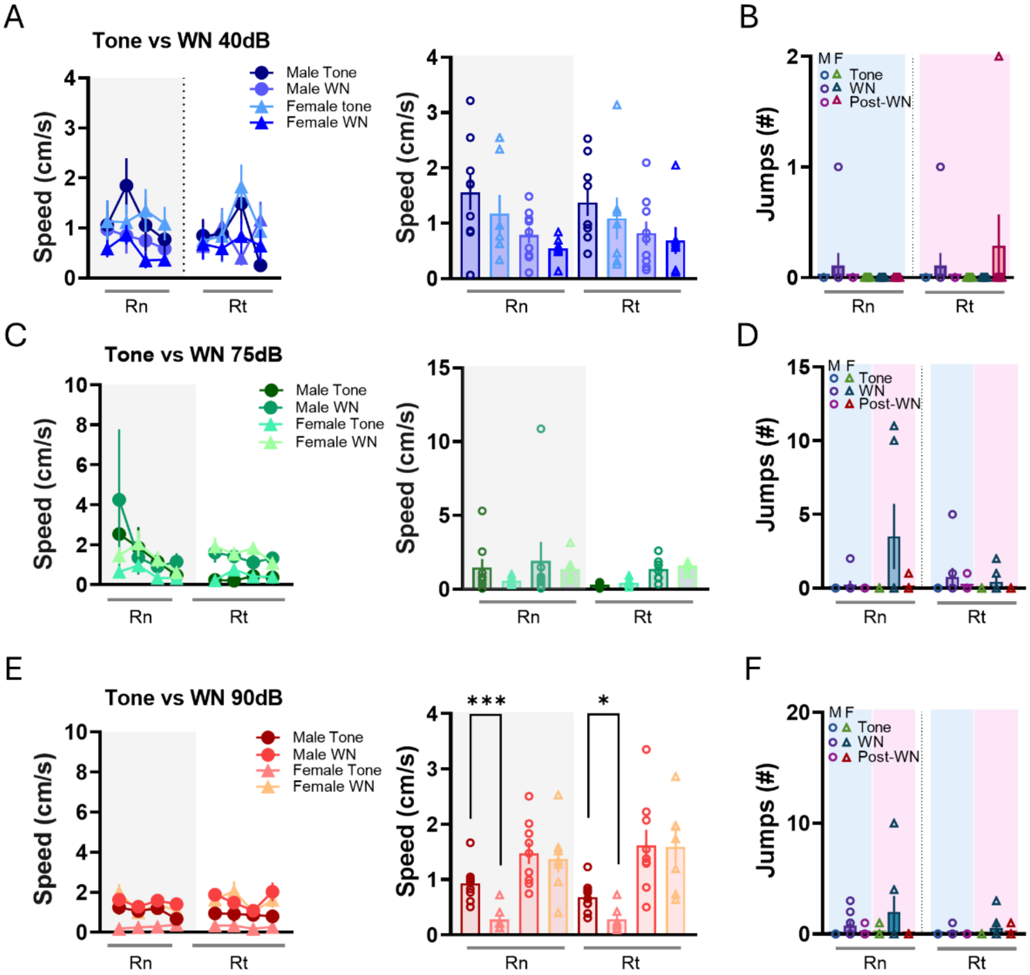


**Supplementary Figure 4. Component locomotor measures at recall.** Speed (cm/s; time course A, C, E left panels, and per-session mean; A, C, E right panels) and escape jumps (number; tone, WN, post-WN epochs; B, D, F) across recall in context B (Rn) and context A (Rt) for the 40 **(A, B)**, 75 **(C, D)**, and 90 dB **(E, F)** cohorts (male/female; M and F in blue and pink shadows respectively). Speed to the tone at 90 dB was higher in males than females (Sex main effect, $F (1, 14) = 26.36$, $p = 0.0002$). Data are mean ± SEM.
